# Beyond bilingualism: multilingual experience, interference control and regional grey matter volume

**DOI:** 10.64898/2026.12.11.773201

**Authors:** Ines Franzolin, Olga Kepinska, Alessandra Rampinini, Raphael Berthele, Narly Golestani, Irene Balboni

## Abstract

Managing multiple languages is expected to place substantial demands on executive functions, yet despite extensive research on the relationships between these functions, bilingualism, and brain structure, relatively little is known about how these relationships extend, across the multilingual spectrum. The present study investigated the relationships between multilingual experience, interference control, and the grey matter volume of brain regions supporting inhibition, as well as the shape of these relationships (i.e., linear or nonlinear). A sample of 112 adults with a wide variety of multilingual backgrounds (2 to 13 known languages) was assessed using a continuous multilingual speaking measure and interference control performance derived from the ANT-I task. Grey matter volumes were extracted from 18 cortical and subcortical regions implicated in inhibitory control, and generalised additive (mixed) models (GAMs) were used to characterise the shape of the relationships. Greater multilingual experience was significantly associated with poorer interference control performance through a linear relationship. In contrast, multilingual experience was not associated with grey matter volume in inhibitory control-related brain regions and did not modulate the relationship between interference control performance and regional brain volume. Interference control performance itself was nonlinearly associated with the volume of the right anterior insula and right putamen, characterised by a negative plateauing and a U-shaped relationship, respectively. These findings indicate a behavioural association between multilingual experience and interference control without a corresponding association with ROI volume, and highlight that relationships beyond bilingualism may differ from those commonly proposed by the bilingual advantage literature. More broadly, they emphasize the importance of characterising multilingualism as a continuous and heterogeneous experience and of examining both linear and nonlinear relationships when investigating its cognitive and neuroanatomical correlates.

## 1 INTRODUCTION

There is an intuitive sense of how effortful the management of multilingualism can be. When individuals speak multiple languages, the inhibitory control effort required to avoid intrusions and unwanted language switching, and to select the appropriate language depending on the audience, is far from trivial. In fact, even monolingual language use places substantial demands on executive functions (EF) due to the constant need for access to semantic representations and to semantic control (Blanco-Elorrieta and Caramazza, 2021; Reilly et al., 2025). These demands are thought to be even greater for bilinguals and multilinguals, as multiple languages must be managed simultaneously. In addition to resolving conflict between competing semantic representations, bilinguals and multilinguals must continuously select the appropriate language, inhibit non-target language(s), maintain the target language, and detect cues indicating when to switch languages (Blanco-Elorrieta and Caramazza, 2021). However, as the majority of research in the field has focused on bilingual samples, it is unclear how these demands might differ beyond bilingualism, across the multilingual continuum.

Given the additional control demands associated with managing multiple languages, researchers have proposed that speaking more than one language may confer advantages on cognitive functioning, particularly in EF (Abutalebi et al., 2013). Consistent with this hypothesis, several influential studies have reported better executive functioning in bilingual individuals compared to monolinguals (for a review, see Antoniou, 2019). For instance, young bilingual adults demonstrated faster reaction times (RTs), and reduced interference and switching costs on the Attention Network Task (ANT) than monolinguals (Costa et al., 2008). Additionally, bilingual middle-aged and older adults showed smaller Simon effect inhibition costs (i.e., smaller RT difference between incongruent and congruent trials) and faster RTs in conditions requiring greater working memory involvement than their monolingual counterparts (Bialystok et al., 2004).

However, the posited advantages of bilingualism on cognitive functions remain the subject of ongoing debate (Antoniou, 2019), and while a slight majority of studies have reported a bilingual advantage, a substantial proportion reported mixed or null results, and studies published after 2013 increasingly fail to replicate the posited bilingual advantage (van den Noort et al., 2019). These inconsistencies may partially reflect a publication bias in favour of positive findings (de Bruin et al., 2015) or point to a more complex pattern of cognitive outcomes, whereby advantages in certain domains may coexist with disadvantages in others (Dentella et al., 2024). They could also reflect a number of other factors, including the way that bi- or multilingualism is typically characterised, whereby highly heterogeneous speakers are classified in a binary manner as being either monolingual or bilingual (Balboni et al., 2026). Furthermore, to date, research on the advantages of language learning (aka: the ’bilingual advantage’) has predominantly focused on bilingualism itself, and relatively few studies have investigated whether and how executive functioning and cognition differ among individuals who speak three or more languages. Among these studies, Rajan and Patil (2023) found significant differences in response inhibition (go-no-go task) between bilingual and quadrilingual college students, with quadrilinguals outperforming bilinguals, while trilinguals showed no significant advantage over bilinguals. In contrast, Chen et al. (2025) found overall faster RTs for bilingual compared to trilingual adults (Stroop task), but not better cognitive control performance, as indexed by a non-significant Stroop effect across groups.

At the brain level, EF networks comprise a distributed set of cortical and subcortical regions. Among these subcortical structures, the basal ganglia (BG), particularly the caudate nucleus and putamen, play a central role in supporting language selection and switching in bilingual individuals while also contributing to domain-general executive control (Hervais-Adelman et al., 2011; Korenar et al., 2023; Niendam et al., 2012; Yee et al., 2024; Zhang et al., 2017). In parallel, co-activation of cortical regions including the bilateral anterior insula (antINS), the bilateral inferior frontal gyrus (IFG), the bilateral dorsolateral prefrontal cortex (DLPFC), the bilateral pre-supplementary motor area (pre-SMA), and the bilateral anterior cingulate cortex (ACC) contribute to language control by supporting response inhibition and selection, conflict monitoring and switching (Abutalebi and Green, 2016; Menon and D’Esposito, 2022; Niendam et al., 2012; Zhang et al., 2017). According to the Neurocognitive Language Control model and Adaptive Control Hypothesis (ACH) (Abutalebi and Green, 2007; Green and Abutalebi, 2013), increasing second language (L2) proficiency results in the convergence of native language (L1) and L2 neuronal networks, which in turn increases the need for inhibitory control to resolve competition and select the intended lexical representations between languages (Abutalebi and Green, 2007; Green and Abutalebi, 2013). Consistent with these predictions, neuroimaging studies have repeatedly reported structural and functional differences between monolingual and bilingual speakers not only within the traditional language network but also beyond it, in regions supporting domain-general cognition (Gallo et al., 2024; Hervais-Adelman et al., 2011, 2018; Watkins and Jenkinson, 2016; Yee et al., 2024).

While these bilingual cognitive control models were originally developed to explain the accommodation of an L2, one can plausibly expect that multilingual experience beyond bilingualism relies even more on EF mechanisms (Poarch, 2018) and on their underlying neural substrate. The question remains open as to the extent and the trajectory of EF differences along the multilingual continuum. Models of bilingual neuroplasticity further propose that the recruitment of this network changes with language experience. According to the Bilingual Anterior-to-Posterior and Subcortical Shift model (BAPSS) (Grundy et al., 2017), the initial stage of language learning relies more on anterior cortical regions, including the ACC and the central executive network (Grundy et al., 2017). This increased recruitment is thought to reflect the high executive demands needed to manage competition and selection within and between languages and to result in the enlargement of grey matter (GM) and white matter volumes (Grundy et al., 2017). As language proficiency and control become automatised, neural recruitment is proposed to progressively shift from anterior control cortical regions toward posterior and subcortical systems (i.e., within the BG) (Grundy et al., 2017). Similarly, the Dynamic Restructuring Model (DRM) proposes that bilingual experience induces dynamic structural adaptations whose magnitude is modulated by the quality and quantity of language exposure (Pliatsikas, 2020). The model proposes an inverted U-shaped pattern consisting of an initial exposure stage of cortical GM expansion in language and domain-general brain regions (e.g., ACC, anterior temporal lobe, IFG, hippocampus), driven by the rapid acquisition of vocabulary (Pliatsikas, 2020). This is proposed to be followed by a consolidation stage during which increasing demands on inhibitory control are accompanied by the renormalisation of cortical and subcortical GM volumes. Finally, the peak-efficiency stage is characterised by reduced GM volume in subcortical structures, including the BG (Pliatsikas, 2020).

Collectively, these models suggest, some more and some less explicitly, that the neuroplastic adaptations associated with (new) language learning and use may follow nonlinear rather than linear trajectories as language proficiency and experience increase. Specifically, structural GM volumes may initially increase before undergoing renormalisation (i.e., expansion-renormalisation) or stabilisation, resulting in potentially nonlinear relationships (i.e., inverted U-shaped trajectory or plateaus). In line with these predictions, Korenar et al. (2023), reported significant nonlinear associations between bilingual experience and the volumes of the caudate nucleus and nucleus accumbens, characterised by positive associations at lower levels of bilingual experience followed by plateaus at higher levels. These predictions raise the question of whether similar patterns may also be observed across a broader range of multilingual experience, beyond the acquisition and use of L2.

However, much of the neuroimaging literature has focused on comparisons between monolinguals and bilinguals or between bilinguals with different levels of L2 proficiency. Relatively fewer studies have investigated brain structural differences in individuals who know more than two languages. Nevertheless, a few studies have reported evidence of subcortical neuroanatomical differences associated with different degrees of multilingual experience, showing that patterns of neural difference beyond bilingualism indeed warrant further investigation. In particular, Hervais-Adelman et al. (2018) investigated the relationship between multilingual experience and subcortical volume and shape in individuals speaking three or more languages. In this work, multilingual language experience was assessed continuously by weighing each known language by its level of spoken proficiency and age of acquisition and summing the resulting values. The authors reported a significant positive relationship between multilingual experience and right caudate nucleus volume, as well as with localised shape differences in two clusters of the left caudate nucleus. Using a different approach, Yee et al. (2024) reported group differences in subcortical region volumes, with patterns consistent with the nonlinear relationships suggested by the DRM. Particularly, they found comparable caudate nucleus volumes in monolinguals, bilinguals, and trilinguals, but significantly larger volumes in quadrilinguals than monolinguals. In contrast, putamen volumes were significantly larger in bilinguals and trilinguals than in both monolinguals and quadrilinguals. These findings suggest that in addition to previous findings related to the degree of proficiency in a given language, the number of known languages is also associated with structural differences in subcortical brain regions, with some evidence of potentially nonlinear patterns (Yee et al., 2024). Differences in these subcortical regions have been associated with inhibitory control performance linked to bilingual experience itself. A recent study showed that greater bilingual experience was associated with better Flanker performance and exhibited an inverted U-shaped relationship with bilateral caudate nucleus GM volumes (Gallo et al., 2024), with bilingual experience moderating the relationship between left caudate nucleus GM volume and Flanker performance during incongruent trials, such that this relationship became progressively weaker as bilingual experience increases (Gallo et al., 2024).

The present study aimed to investigate the relationships between multilingual experience (operationalised using a measure that combines the number of languages with their proficiency levels), interference control, and the GM volume of brain regions supporting inhibitory control in a sample with a wide distribution of multilingual experience. Multilingualism was quantified using a continuous entropy score (Kepinska et al., 2023, 2025), accounting for both the number of languages known and the relative distribution of self-reported speaking proficiency across these languages. This approach therefore allowed us to better characterise individual differences in multilingual experience along a continuum that combines the number of known languages with their spoken proficiency levels, rather than artificially categorising participants based solely on the number of languages known. Further, in this study, we used Generalised Additive (Mixed) Models (GAMs) (Hastie and Tibshirani, 1986; Wood, 2017) to characterise the presence and shape of the relationships between multilingual experience, inhibitory control, and the GM volume of inhibition-related brain regions. Inhibitory control – more specifically, interference control – was assessed using the flanker congruency effect of the ANT-I.

Specifically, we examined whether greater multilingual experience was associated with better interference control; whether regional volume in brain areas supporting inhibitory control varied in relation to multilingual experience, interference control or their interaction; and whether any such relationships were linear or nonlinear. We predicted a positive relationship between multilingual experience and interference control (following the ACH, Green and Abutalebi, 2013) with the association becoming progressively smaller and potentially plateauing at the higher end of the multilingual distribution, as proposed by the BAPSS Grundy et al., 2017 and the DRM models Pliatsikas, 2020). Regarding brain anatomy, different shapes of the brain-behavioural association were expected depending on the model of experience-dependent neuroplasticity and brain area considered (Grundy et al., 2017; Pliatsikas, 2020). In line with this, we modelled the brain-behavioural associations using both linear and non-linear approaches. Importantly, given the cross-sectional nature of our study, these hypothesised associations can not be interpreted as evidence of neuroplastic change over time, but rather as patterns potentially consistent with those proposed by models of experience-dependent neuroplasticity. Finally, we expected an interaction between multilingual experience and interference control in relation to the GM volumes of brain regions supporting inhibition.

## 2 MATERIALS AND METHODS

### 2.1 Participants

The data used in the present study included data from the publicly available NEBULA101 dataset (Rampinini et al., 2025), as well as additional, previously unreleased data from polyglot participants recruited as part of the same study. The final sample included in all analyses consisted of 112 individuals (78 females) with diverse multilingual backgrounds, reporting knowledge of between 2 and 13 languages (*M* = 5.26, median = 5.0, *SD* = 2.35). Of these, 107 participants reported French as their L1, while the remaining participants reported respectively English (*n* =3), Portuguese (*n* =1), and Malagasy (*n* =1) as their first language. Participants were between 18 and 46 years old (*M* = 24.09, *SD* = 5.33) and were recruited from the French-speaking region of the Geneva area of Switzerland and from the adjacent French border area. Participants’ degree of multilingualism was quantified using a continuous multilingual score (see section 2.3.1), ranging from 0.5 to 2.3 (*M* =1.32, median= 1.3, *SD* = 0.38).

### 2.2 Procedure and task administration

The NEBULA101 dataset (Rampinini et al., 2025) includes a broader test and brain imaging battery conducted over 4 sessions. Detailed information regarding all the measures collected is available in previous publications, in which these measures were also analysed (Balboni et al., 2025; Rampinini et al., 2025, 2024). The following sections will describe only data relevant to the present investigation.

The experiment was approved by the Cantonal ethical committee of the State of Geneva (CCER Protocol N. 2021–01004). Each participant provided informed consent before experimentation.

### 2.3 Tasks and questionnaires

#### 2.3.1 LEAP-Q

Participants’ multilingual experience was assessed using the Language Experience and Proficiency Questionnaire (LEAP-Q; Marian et al., 2007), adapted to the maximum number of languages reported by participants. The LEAP-Q was adapted into French and checked by French-speaking members of the team. Participants answered self-report questions regarding language competence, age of acquisition, and context of exposure for each language they reported having some knowledge of. Specifically, for each reported language, participants rated their written and oral comprehension, speaking, and reading skills, as well as their subjective level of proficiency and accent, dominance, and preferred contexts of use.

In the present study, participants’ degree of multilingualism was quantified using a continuous multilingual entropy score calculated from their responses to the LEAP-Q (Marian et al., 2007). This score was computed following Kepinska et al. (2023, 2025), using Shannon’s entropy equation (H; Shannon, 1948). Each reported language was weighted by its self-reported speaking proficiency as a proportion of the participant’s summed proficiency ratings across all reported languages. The resulting measure therefore integrates the size of the reported language repertoire with the relative proficiency profile across those languages. This approach allowed us to better characterise the nuanced experience of each participant and to avoid artificially categorising participants based only on the number of languages known. Self-reported speaking proficiency was selected because we hypothesised that speaking might be more closely related to EF than other language skills, such as comprehension or reading.

The multilingual experience score was standardised before modelling.

#### 2.3.2 ANT-I

The ANT-I task uses RTs obtained during a flanker task to measure the efficiency of three attentional networks - the orienting, alerting, and executive control networks (Callejas et al., 2005). In the present study, inhibitory control, more specifically interference control, was assessed using the flanker congruency effect of the ANT-I executive control component.

The task included 18 conditions resulting from the combination of 3 factors: 2 alerting conditions (sound vs. no sound) x 3 orienting conditions (cued, uncued, or no cue) x 3 executive control conditions (congruent, incongruent, or neutral). Participants completed 20 practice trials with feedback and 3 blocks of 144 experimental trials without feedback, resulting in 24 trials per condition (8 per block).

Throughout the task, a fixation cross was displayed at the centre of the screen. Each trial began with a variable fixation period (400–1600 ms), followed by either a 50 ms alerting tone (2000 Hz) or 50 ms of silent fixation (e.g., the 2 alerting conditions). After a second 400 ms fixation period, a 100 ms orienting cue appeared either at the target location (valid condition) or at the opposite location (invalid condition); in the no-cue condition, no cue appears during the equivalent 100 ms interval. Following a further 400 ms fixation period, the central target and surrounding flankers were presented. The flankers could be congruent, incongruent, or neutral with respect to the target, constituting the 3 executive control conditions. Participants were instructed to respond as quickly and accurately as possible by indicating the direction of the central target using the computer keyboard, pressing the “A” key for left-pointing targets and the “L” key for right-pointing targets (Figure 1A).

**Figure 1.**
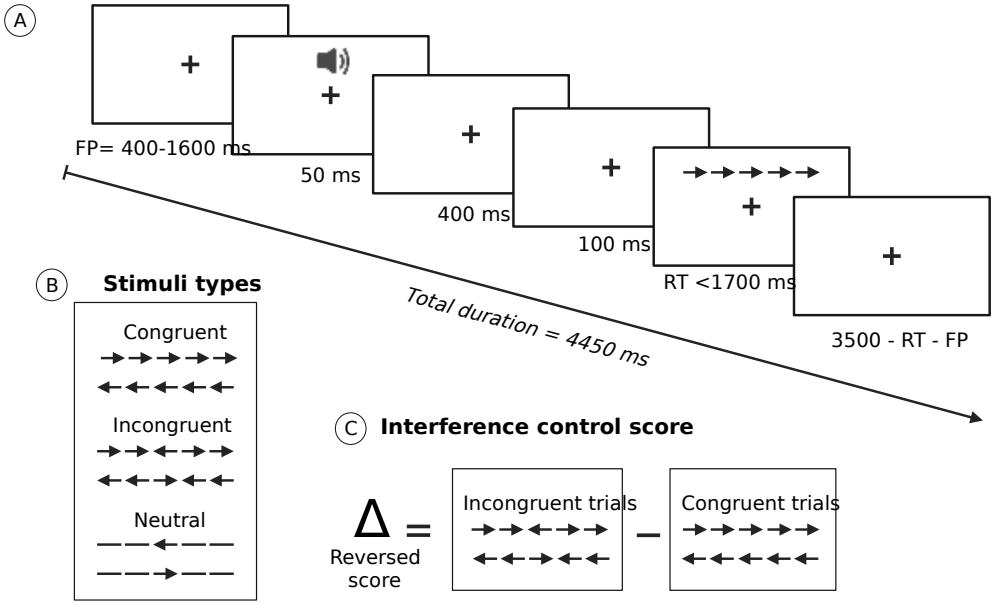
(A) Experimental procedure for the ANT-I task, **(B)** Stimuli used in the experimental procedure during the response phase, **(C)** Interference control score calculation (the interference effect was reversed-coded so that higher scores indicated better interference-control performance.)

Before analysis, extreme RT values (*<*200 ms and *>*1200 ms) in the executive control condition were removed and only correct-response trials were included in the RT analyses (Ishigami and Klein, 2010). Interference control ability was measured by comparing trials on which the arrows around the central flankers were congruent or incongruent with respect to the target. Congruent trials were expected to result in faster RTs than the incongruent trials because of the interference generated by incongruent flankers (Figure 1B). The interference control score was calculated by subtracting congruent trails to incongruent trails, such that smaller differences in mean RT between incongruent and congruent trials therefore indicated lower interference costs and better interference control (Figure 1C).

For ease of interpretation, the interference control score was reverse-coded and standardised before modelling, such that higher scores represented smaller RT differences (i.e., lower interference costs and better interference control), whereas lower scores represented larger RT differences (i.e., higher interference costs and poorer interference control).

### 2.4 Structural MRI (sMRI)

MRI acquisition was conducted at the Foundation Campus Biotech, Geneva, using a 3T Magnetom Prisma Siemens MRI scanner equipped with a 64-channel head and neck coil. Structural MRI data were acquired using T1-weighted MPRAGE (Mugler III and Brookeman, 1990) and MP2RAGE (Marques et al., 2010) sequences. The MPRAGE sequence was acquired in the sagittal plane with the following parameters: repetition time (TR) = 2300 ms, echo time (TE) = 3.26 ms, inversion time (TI) = 900 ms, flip angle = 9°, and isotropic voxel size = 1 × 1 × 1 mm^3^. The MP2RAGE sequence was also acquired in the sagittal plane with TR = 5000 ms, TE = 2.90 ms, TI1/TI2 = 700/2500 ms, flip angles = 4°/5°, and isotropic voxel size = 1 × 1 × 1 mm^3^.

Both MPRAGE and MP2RAGE (Mugler III and Brookeman, 1990; Marques et al., 2010) sequences were skull-stripped with optiBET (Lutkenhoff et al., 2014) and subsequently visually controlled by trained researchers. The skull-stripped T1-weighted MPRAGE and MP2RAGE images were jointly processed in FreeSurfer (version 7; Fischl, 2012), with both images used to enhance the quality and signal-to-noise ratio of the anatomical reconstruction. Final quality control was conducted using qatools.py, followed by visual checks in FreeView (Fischl, 2012) by trained researchers.

### 2.5 Brain regions of interest

Regions of interest (ROIs) were selected a priori based on meta-analytic evidence identifying cortical and subcortical regions consistently involved in executive control and, more specifically, inhibitory control (Niendam et al., 2012; Zhang et al., 2017). Cortical and subcortical ROI volumes were then calculated and extracted using FreeSurfer (version 7; Fischl, 2012). The selected cortical ROIs were bilateral ACC (A24rv), antINS (dIa, vIa), DLPFC (A46, A9/46d, A9/46v, A9l), IFG (BA44; A44d, A44op, A44v, BA45; A45c, A45r, IFS, BA47; A12/47l, A12/47o) and pre-SMA (A6dl, A6m, A6vl) (Figure 2A). Each cortical ROI was defined by combining specific anatomical subdivisions from the Human Brainnetome Atlas (Fan et al., 2016), as indicated by the corresponding atlas labels in parentheses. The selected subcortical ROIs comprised the bilateral caudate nucleus and putamen, and were extracted using the ASEG Atlas (Fischl, 2012) (Figure 2B).

**Figure 2.**
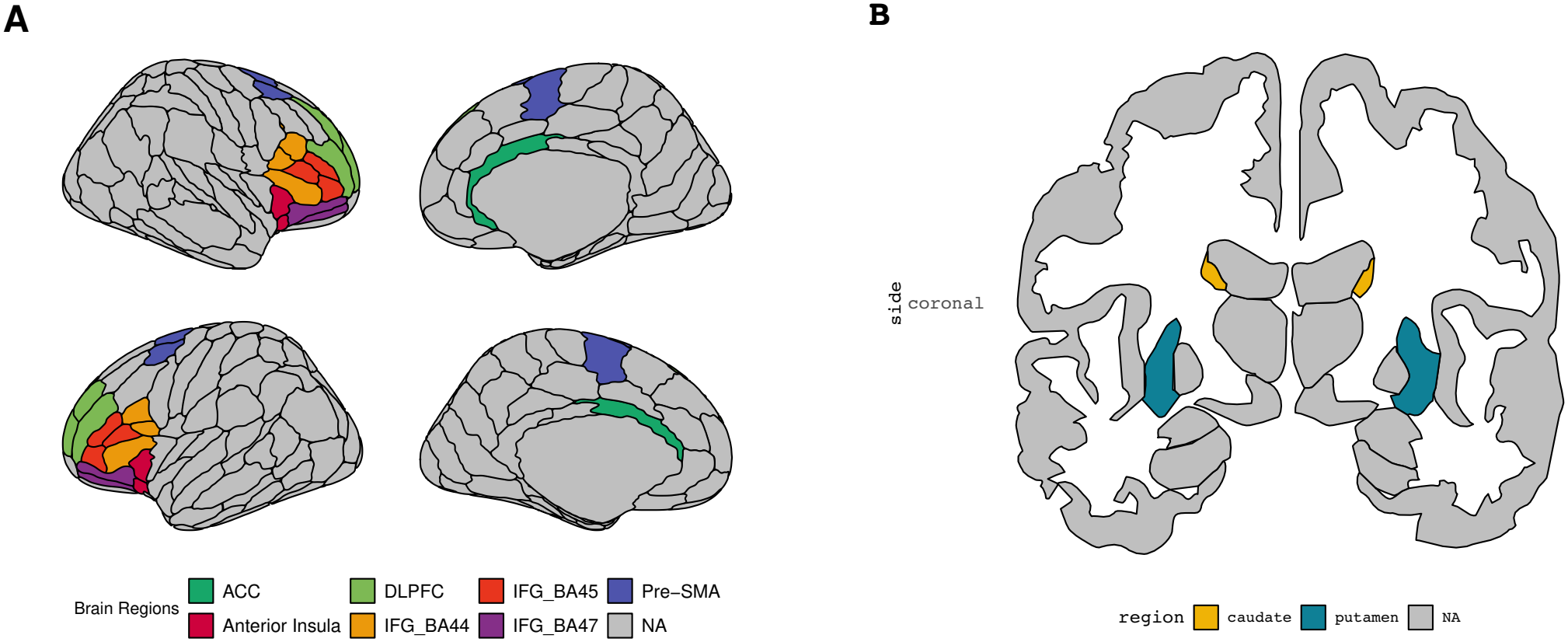
Cortical and subcortical ROIs selected to investigate the relationships between multilingual experience, inhibitory control, and brain volumes of regions known to underlie inhibition. Coloured regions correspond to the ROIs included in the analyses, whereas grey regions (NA) were not analysed. **(A)** Cortical areas from the Human Brainnetome Atlas (Fan et al., 2016), including the bilateral ACC, antINS, DLPFC, IFG (BA44, BA45, BA47) and Pre-SMA. **(B)** Subcortical areas from the ASEG Atlas (Fischl et al., 2002), including the bilateral caudate nucleus and putamen.

Total brain volume and each ROI brain volume were separately standardised before modelling.

### 2.6 Statistical analyses

Generalised additive models (GAMs) (Hastie and Tibshirani, 1986) and generalised additive mixed models (GAMMs) (Wood, 2017) were implemented using the R package *mgcv* (Wood, 2017). GAMs were used for the behavioural analyses to investigate the shape of the relationships between multilingual experience and interference control, whereas GAMMs were used for the brain-volume analyses, with participant ID included as a random intercept to account for repeated ROI measurements within individuals. Strictly linear models may underfit complex relationships, whereas overly flexible models may risk overfitting. GAMs and GAMMs provide flexible modelling frameworks that allow both linear and nonlinear relationships to be modelled, enabling the appropriate degree of flexibility to be determined while maintaining model interpretability.

#### Interference control and multilingual experience analyses

Two GAMs were fitted and compared: a linear model in which the multilingual experience score was entered as a linear predictor of interference control, and a smooth model in which it was modelled using a smooth spline *(s)*, allowing the relationship to deviate from linearity when supported by the data. Both models used a Gaussian error distribution and included age and sex as linear control variables. Detailed formulas for the behavioural GAMs are provided in Section 1.1 of the Supplementary Material.

#### Multilingual experience, interference control and ROI volume analyses

We investigated the relationships of ROI volume with multilingual experience and interference control using GAMMs. Again, linear and smooth GAMMs were fitted and compared. The linear model included multilingual experience, interference control and ROI as main effects, together with all possible two- and three-way interactions between them, modelled as parametric terms. The smooth model retained the linear main effects of multilingual experience, interference control and ROI, as well as the linear interaction between multilingual experience and interference control, while using ROI-specific smooth splines *(s)* to allow the associations of multilingual experience and interference control with volume to deviate from linearity when supported by the data. In addition, an ROI-specific tensor-product smooth *(ti)* was included to allow the joint association of multilingual experience and interference control with ROI volume to vary nonlinearly across ROIs (a three-way interaction). Both models used a Gaussian error distribution and included age, sex and total brain volume as linear control variables. Participant ID was included as a random intercept *(bs = ”re”)* to account for the non-independence of multiple ROI volume measurements obtained from the same participant. Detailed formulas for the brain GAMMs are provided in Section 1.2 of the Supplementary Material.

To enable model comparison, all models were initially estimated using Maximum Likelihood (ML) (Fisher, 1922). For both the behavioural and brain analyses, the linear model was compared with the corresponding smooth model using the Akaike Information Criterion (AIC) (Leeuw, 1989). For each set of analyses, the model selected based on AIC was subsequently refitted using Restricted Maximum Likelihood (REML) (Corbeil and Searle, 1976) to obtain reliable estimates of linear and smooth parameters, random effects, and variance components, which were used for statistical inference and interpretation. In the results section, only the model type providing the better fit is discussed in detail. Finally, to account for testing effect under two model specification, *p*-values were corrected using false discovery rate (FDR) (Benjamini and Hochberg, 1995). Each correction was applied separately for each ROI and each effect (i.e., multilingual experience score, reversed interference control score, and their interaction), and included the *p*-values of the two corresponding hypothesis tests (i.e., smooth term and linear term). FDR-corrected *p*-values are reported here, and effects were considered significant at an FDR-adjusted *p <* .05. Uncorrected *p*-values are provided in the Supplementary Material (Table S1, S2, S3, and S4).

## 3 RESULTS

### 3.1 Behavioural models

The behavioural models investigated the relationship between interference control and multilingual experience. Model comparison based on AIC indicated that allowing nonlinear relationships between ROI volumes and multilingual experience and interference control resulted in a poorer fit (AIC = 312.0102) than a model assuming exclusively linear relationships (AIC = 312.0102, ΔAIC = 0.0001).

The linear GAM revealed a significant negative relationship between interference control and multilingual experience (*β* = -0.202, *SE* = 0.100, *t* = -2.03, FDR *p*-value = .045) (Figure 3). The model explained a modest proportion of variance (*R*^2^_adj_ = 0.106) and accounted for 13.1% of deviance (*N* = 112). Full model results, including the effects of the control variables, are provided in Supplementary Table S1. The smooth behavioural GAM yielded comparable results, also revealing a significant negative linear relationship between interference control and multilingual experience (*F* = 4.127, *edf* = 1, FDR *p*-value = .045). For completeness, the corresponding smooth fit (Figure S1), an overlay of the linear and smooth model fits (Figure S2), and the full results of the non-selected GAM (Table S2) are provided in the Supplementary Material.

**Figure 3.**
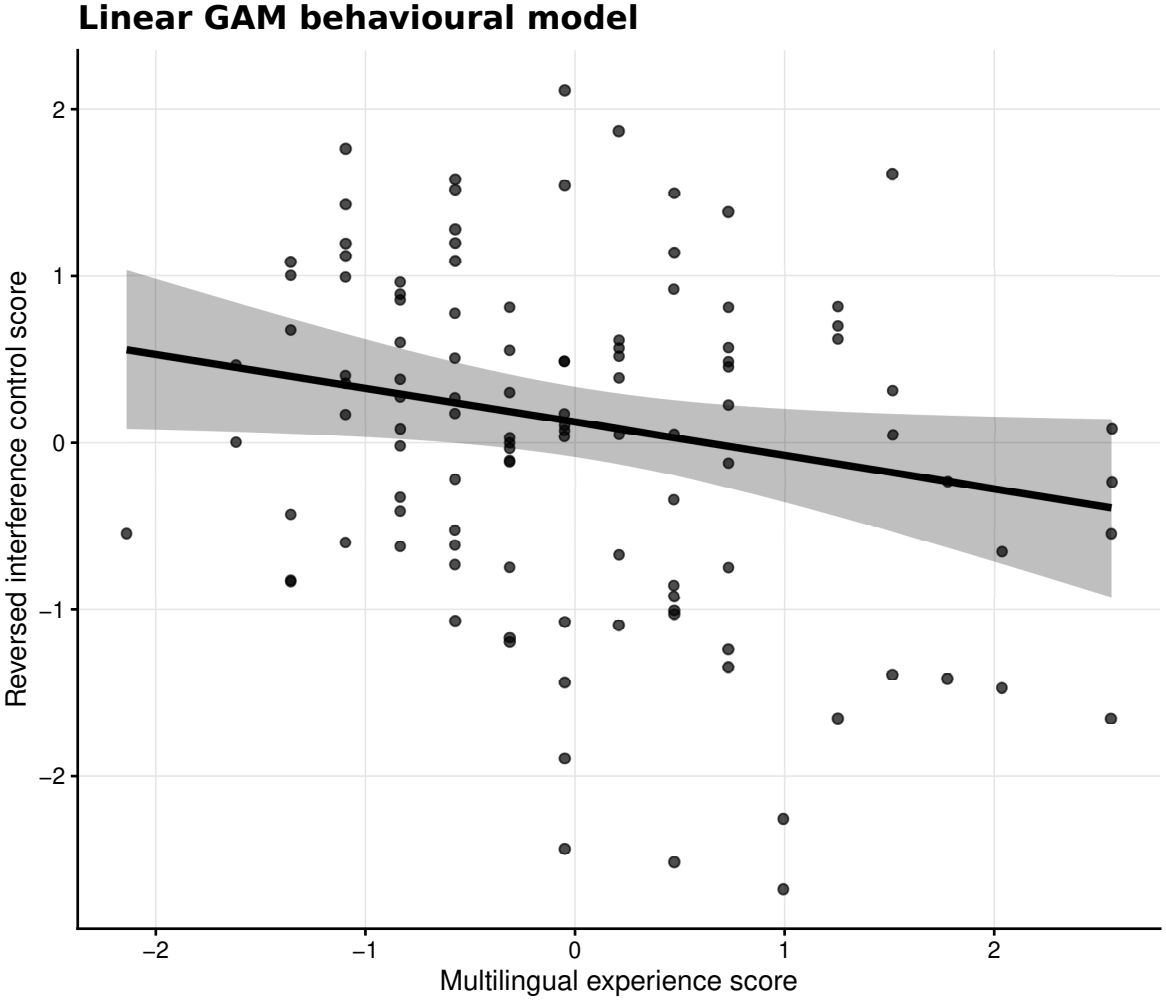
Relationship between inhibitory control and multilingual experience. The figure illustrates the significant negative linear relationship between the multilingual experience score (x-axis) and the reverse-coded interference control score (Y-axis: higher scores indicate better interference control performance). The solid line represents the fitted linear GAMM, and the shaded area denotes the 95% confidence interval. All reported *p*-values are FDR-corrected to account for testing effect under two model specifications (i.e., linear and smooth GAMMs), effects were considered significant at an FDR *p <* .05 (Benjamini and Hochberg, 1995).

### 3.2 Brain models

The brain models investigated the relationships between the selected ROIs, multilingualism experience, and interference control. Model comparison based on AIC indicated that allowing nonlinear relationships between ROI volumes and multilingual experience and interference control resulted in a better fit (AIC = 4867.650) than a model assuming exclusively linear relationships (AIC = 4874.794, *δ* AIC = 7.144).

The selected smooth GAMM revealed no significant parametric (i.e. linear) effects multilingual experience (*β* = -0.098, *SE* = 0.087, *t* = -1.13, FDR *p*-value = .258) or interference control (*β* = 0.025, *SE* = 0.091, *t* = 0.28, FDR *p*-value = .783), and no significant parametric interaction between them (*β* = -0.011, *SE* = 0.147, *t* = -0.07, FDR *p*-value = .942). These parametric terms capture the average linear association across all 18 ROIs and therefore do not preclude region-specific effects. None of the ROI-specific smooth terms relating multilingual experience to regional volume was significant. However, the ROI-specific smooth terms for interference control identified significant nonlinear associations with regional volume (1) an initially negative relationship with a plateau at higher interference control scores in the right antINS (*edf* = 1.71, *F* = 3.73, FDR *p*-value = .024) (Figure 4) and (2) a U-shaped relationship with the right putamen (*edf* = 2.66, *F* = 2.69, FDR *p*-value = .039) (Figure 5). No significant three-way interactions between multilingual experience, interference control, and ROI volumes were found. Full model results, including the effects of the control variables and non-significant relationships, are provided in Supplementary Table S4.

**Figure 4.**
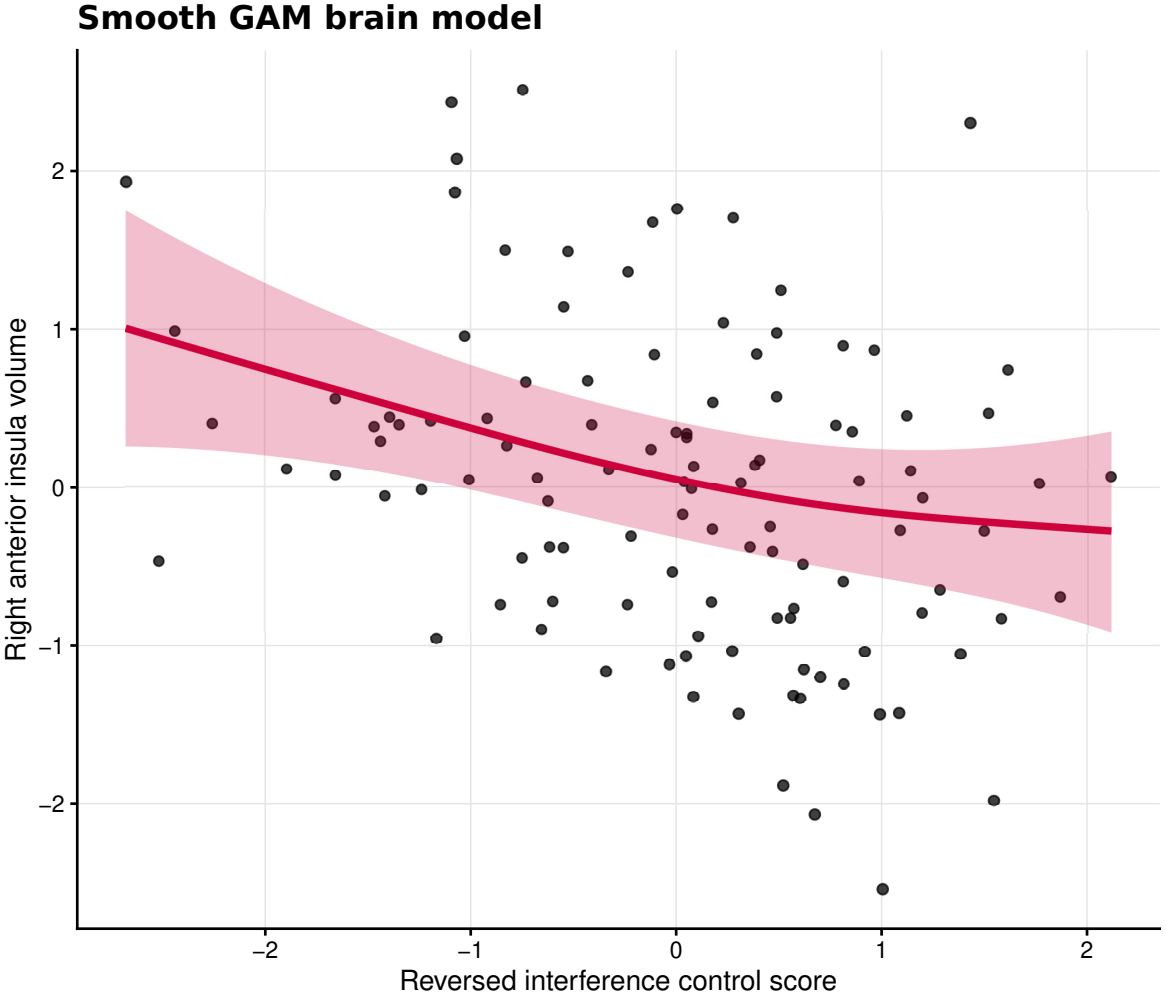
Relationship between the right anterior insula volume and inhibitory control. The figure illustrates the significant nonlinear negative relationship between the reverse-coded interference control score (X-axis: higher scores indicate better interference control performance) and the right anterior insula volume (Y-axis), characterised by an initially negative relationship with a plateau at higher interference control scores. The solid line represents the fitted smooth GAMM, and the shaded area denotes the 95% confidence interval. All reported *p*-values are FDR-corrected to account for testing effect under two model specifications (i.e., linear and smooth GAMMs), effects were considered significant at an FDR *p <* .05 (Benjamini and Hochberg, 1995).

**Figure 5.**
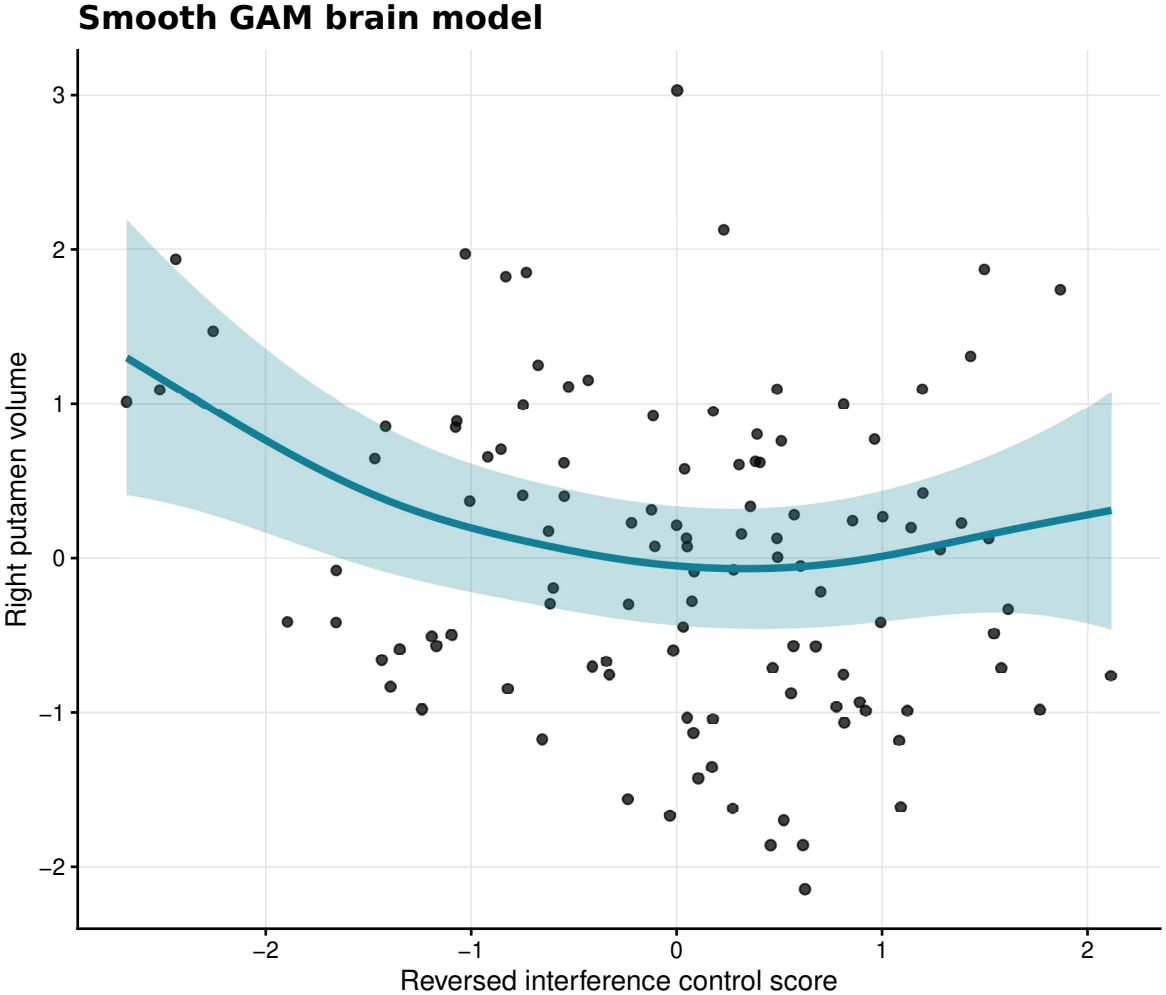
Relationship between the right putamen volume and inhibitory control. The figure illustrates a U-shaped relationship between the reverse-coded interference score (X-axis: higher scores indicate better interference control performance) and the right putamen volume (Y-axis). The solid line represents the fitted smooth GAMM, and the shaded area denotes the 95% confidence interval. All reported *p*-values are FDR-corrected to account for testing effect under two model specifications (i.e., linear and smooth GAMMs), effects were considered significant at an FDR *p <* .05 (Benjamini and Hochberg, 1995).

The linear GAMM likewise revealed significant relationships between interference control and ROI volumes. Specifically, significant negative linear relationships were found for the right antINS (*β* = -0.410, *SE* = 0.111, *t* = -3.70, FDR *p*-value *<*.001 ), right putamen (*β* = -0.277, *SE* = 0.111, *t* = -2.50, FDR *p*-value = .025), left antINS (*β* = -0.294, *SE* = 0.111, *t* = -2.66, FDR *p*-value =.016), and left putamen volumes (*β* = -0.300, *SE* = 0.110, *t* = -2.71, FDR *p*-value = .013).

Thus, both models identified significant relationships between interference control and the volumes of the right antINS and right putamen, although the fitted shapes of these relationships differed. Furthermore, significant relationships involving the left antINS and left putamen were observed only in the linear GAMM (FDR *p*-value = .016 and FDR *p*-value = .013, respectively), and not in the smooth GAMM (FDR *p*-value = .184 and FDR *p*-value = .061, respectively). For completeness, the corresponding linear fit (Figure S3), an overlay of the linear and smooth model fits (Figure S4), and the full results of the non-selected GAMM (Table S3) are provided in the Supplementary Material.

## 4 DISCUSSION

The present study had three main objectives: (1) to investigate the relationships between multilingual experience and interference control, (2) to investigate the relationships between multilingual experience, interference control, and the brain volumes of regions known to underlie inhibition, and their interactions. Further, when such relationships were observed, we aimed to (3) explore the shape of these relationships.

We first investigated the relationship between multilingual experience and interference control. The behavioural analyses revealed a significant negative linear relationship between multilingual experience and interference control scores. Contrary to our prediction, the relationship was negative rather than positive, and linear rather than nonlinear, with higher multilingual experience scores being associated with lower interference control scores. The direction of the relationship contrasts both with our prediction and with the bilingual advantage literature (for reviews, see Adesope et al., 2010; Grundy, 2020; van den Noort et al., 2019). However, as mentioned, the evidence supporting the presence of a ”bilingual advantage” has become increasingly mixed in the past decade, with recent studies increasingly reporting null or contradictory results (de Bruin et al., 2015; van den Noort et al., 2019).

A plausible explanation for the observed negative relationship is that it may reflect increasing cognitive demands associated with managing multiple languages, in particular when the number exceeds two languages, although this interpretation remains speculative. Supporting this interpretation, Chen et al. (2025), found that bilinguals outperformed trilinguals on tasks assessing inhibitory control, updating, and mental set shifting. This pattern is in line with cognitive load theory (Sweller et al., 1998), that managing more than two languages may impose greater cognitive demands than bilingualism alone, thereby placing increased demands on individuals’ limited cognitive resources. Consequently, multilingual experience beyond bilingualism may no longer enhance executive functioning but instead place greater strain on executive processes, with additional language experience not necessarily conferring further cognitive benefits. Although this interpretation is consistent with our findings, it remains speculative, as cognitive load was not directly assessed in either the present study or previous work.

Additionally, future studies could consider incorporating additional dimensions of multilingual experience, as for example, manner of acquisition, could provide valuable insights. Mohammed et al. (2026) showed that high levels of experience with formally learned languages was associated with better working memory performance, whereas the opposite pattern was observed for higher levels of experience with informally learned languages. . Likewise, accounting for lexical and grammatical distance between known languages 406 may modulate associations with executive functioning. Consistent with the possibility that language typology plays a role in domain general cognitive skills, (Ljungberg et al., 2020) reported a pattern of better episodic-memory performance among bilinguals speaking relatively similar languages than among those speaking more distant languages. Consistent with the relevance of language typology, but cautioning against a simple directional prediction, a recent systematic review found strong evidence that language distance modulates bilingual neurocognition, while evidence was mixed as to whether adaptations are stronger for similar or more distant language pairs (Leivada et al., 2026). Finally, future work could also incorporate qualitative aspects of language-switching practices. As proposed by the UBET framework, neurocognitive adaptations depend on different factors of language experience, including language switching (DeLuca et al., 2020). In line with this view, freely switching between languages appears to be less effortful, hence resulting in less training of the executive control system than constrained switching due to contextual demands (Blanco-Elorrieta and Pylkkänen, 2017; Blanco-Elorrieta and Caramazza, 2021). Although switching practices were not included in the study, highly multilingual individuals may be more likely to live in multilingual environments where languages are shared among interlocutors, allowing predominantly free language switches. In contrast, individuals speaking fewer languages may more often communicate in contexts where language choice is constrained by their interlocutors or by the interactional context (i.e., single-language context), resulting in stronger executive control demands. This posited interaction between level of multilingualism and contextual multilingual characteristics could partly explain the negative relationship between multilingual experience and interference control observed in the present study and should be explored in future work.

Importantly, the negative association raises the possibility that, beyond the conventional monolingual-bilingual comparison, higher levels of multilingual experience may be associated with poorer interference control. It should not, however, be interpreted as evidence that multilingualism has generally adverse effects on executive functioning. Because the present study did not include participants who could be considered strictly monolingual, it cannot determine whether a bilingual advantage exists for people conventionally categorised as speaking two compared with one language, or whether the negative association observed among multilingual range constitutes a disadvantage relative to monolinguals.

The second aim of this study was to investigate both the relationships and the interactions between multilingual experience, interference control, and the volume of brain regions known to underlie inhibitory control. The brain structural analysis revealed no significant relationships between multilingual experience and ROI volumes; additionally, most ROI volumes were not associated with the interference control score, except for two nonlinear relationships between the interference control score and the volume of the right anterior insula and putamen. Specifically, we found: 1) an initially negative relationship with a plateau at higher interference control scores in the right anterior insula and 2) a quadratic U-shaped relationship with the right putamen. Additionally, no interactions between multilingual experience, interference control, and the ROI volumes were found.

In more detail, contrary to our prediction and in contrast to our behavioural findings, multilingual experience was not associated with the volume of brain regions known to underlie inhibitory control, despite the relationship between multilingual experience score and interference control score observed in our behavioural analyses and a substantial body of neuroimaging research reporting such associations (Grogan et al., 2012; Hayakawa and Marian, 2019; Hervais-Adelman et al., 2018; Kepinska et al., 2023, 2025; Korenar et al., 2023; Marin-Marin et al., 2022; Mårtensson et al., 2012; Midrigan-Ciochina et al., 2024; Pliatsikas et al., 2017; Yee et al., 2023, 2024). The absence of significant relationships was particularly unexpected in key subcortical regions, as structural differences within the basal ganglia have emerged as one of the most consistent neuroanatomical findings associated with multilingual experience (Grundy et al., 2017). In particular, this contrasts with our previous finding that multilingual experience was positively associated with caudate nucleus volume (Hervais-Adelman et al., 2018). In that study, approximately half of the sample were prospective simultaneous interpreters and thus potentially selected for higher language-learning aptitude and executive-control skills, irrespective of the number of languages they spoke. By contrast, participants in the present study had a wide range in language aptitude (Balboni et al., 2026), which could have added unexplained variance and weakened a direct association between multilingual experience and caudate nucleus volume. Given previous reports of nonlinear relationships between multilingual experience and the volumes of basal ganglia nuclei (Korenar et al., 2023; Yee et al., 2024) and according to the DRM (Pliatsikas, 2020), we had specifically predicted that similar nonlinear relationships would emerge in the present study, but this prediction was also not supported. One possible explanation concerns how multilingualism was operationalised. The entropy score combines repertoire size with the relative distribution of self-reported speaking proficiency. Neuroanatomical associations driven primarily by proficiency within a particular additional language may therefore not generalise to this broader measure of multilingual experience. Another possible methodological explanation is that structural differences may be spatially restricted within anatomically defined ROIs. Consequently, averaging GM volume across an entire ROI may have obscured subtle differences within specific subregions. However, exploratory vertex-wise analyses restricted to the cortical ROIs were also non-significant (see Supplementary Material). These analyses did not assess potential localised differences within the subcortical ROIs.

In contrast with our prediction, most of the selected ROIs were not associated with the interference control score either. However, a nonlinear relationship was observed between the interference control score and the right anterior insula volume. The bilateral anterior insula is a key component of the salience network, involved in detecting behaviourally relevant stimuli and coordinating the engagement of the central executive and default mode networks, with the right anterior insula specifically playing an important role in attention control (Molnar-Szakacs and Uddin, 2022; Uddin et al., 2017). The observed negative relationship, which progressively plateaued at higher interference scores, was broadly consistent with our prediction that differences in the right anterior insula volume would become less pronounced beyond a certain level of interference control performance. In contrast, the observed U-shaped relationship between the right putamen volume and interference control score was unexpected. While the involvement of the basal ganglia is consistent with its role in executive control, particularly for the right putamen for action and thought suppression (Guo et al., 2018; Nakajima et al., 2022), the U-shaped relationship observed here shows that larger right putamen volumes were associated with both lower and higher interference control scores. This pattern does not support a straightforward interpretation of smaller volumes as reflecting greater processing efficiency. However, given the cross-sectional design of the present study, this interpretation remains speculative.

No significant interactions were found between multilingual experience, interference control performance, and the volume of inhibitory control-related ROIs. This finding contrasts with recent studies showing that bilingual experience, assessed through a continuous measure incorporating L2 proficiency, exposure, and age of acquisition, moderated the relationship between left caudate nucleus volume and Flanker performance (Gallo et al., 2024). Other evidence has also linked higher L2 vocabulary proficiency to better performance on the Simon task and lower activation in cognitive control regions (Jia, 2022). However, as discussed above, differences in how multilingual experience was operationalised, particularly the inclusion of both the number of languages and proficiency in our score, together with the absence of participants at the lower end of the multilingual continuum (i.e. participants often categorised as monolinguals), may partly explain why these expected interactions were not observed. Moreover, as noted above, our sample included few participants at the lower end of the multilingual continuum, including individuals who might have been classified as monolingual in previous studies. Moderation effects observed in the monolingual-bilingual comparisons may therefore be weaker or more difficult to detect within a predominantly multilingual sample.

A limitation to the present study is its cross-sectional design, which provides only a single snapshot of the relationships between multilingual experience, interference control, and brain structure. Longitudinal studies following individuals across different stages of language learning would provide valuable insight into the dynamics of multilingual adaptation and allow the predictions of the DRM (Pliatsikas, 2020) and the BAPSS (Grundy et al., 2017) to be tested more directly. However, such studies are exceptionally challenging to conduct in practice.

## 5 CONCLUSION

In conclusion, the findings of the present study indicate a dissociation between cognitive and structural findings, whereby higher multilingual entropy was associated with lower interference control, but was not associated with differences in the volume of underlying inhibitory control ROIs. Similarly, multilingual experience did not appear to modulate the relationship between interference control performance and the volume of inhibition-related ROIs. In contrast, nonlinear relationships were observed between interference control score and the volume of the right anterior insula and right putamen, characterised by a negative plateauing relationship and a U-shaped relationship, respectively. These findings point to the complexity of the relationships between multilingual experience, cognitive functions, and brain structure, and the importance of considering individual differences in language experience. Future studies should include participants spanning the full spectrum of language experience, including monolinguals, to better characterise these relationships.

## CONFLICT OF INTEREST STATEMENT

The authors declare that the research was conducted in the absence of any commercial or financial relationships that could be construed as a potential conflict of interest.

## AUTHOR CONTRIBUTIONS

I.F.: Conceptualisation, Data curation, Formal Analysis, Investigation, Methodology, Visualisation, Writing – original draft, and Writing – review & editing. O.K.: Conceptualisation, Formal Analysis, Writing – review & editing. A.R.: Data curation, Project administration, Writing – review & editing. R.B.: Conceptualisation, Funding acquisition, Writing – review & editing. N.G.: Conceptualisation, Funding acquisition, Writing – review & editing. I.B.: Conceptualisation, Data curation, Formal Analysis, Investigation, Methodology, Project administration, Visualisation, and Writing – review & editing.

## FUNDING

This work was supported by the Swiss National Science Foundation [Grant #100014_182381], and by the NCCR Evolving Language, Swiss National Science Foundation [Agreement #51NF40_180888].

## ACKNOWLEDGMENTS

We would like to thank Michael Erard, Richard Simcott, Alexandre Teiga, Susan Fitzgerald, Lane Greene, Hugues Pluvinage and Swiss Radiotelevision for their help in the recruitment of participants, and Sevil Maghsadhagh for her help in the FreeSurfer quality control.

## SUPPLEMENTAL DATA

The Supplementary Material for this article can be found online at:Supplementary Material

## DATA AVAILABILITY STATEMENT

The majority of the raw data analysed in this study are publicly available in the [NAME OF REPOSITORY] repository at [DOI/LINK].

## Notes

### Competing Interest Statement

The authors have declared no competing interest.

