## Supplementary Material for "Beyond bilingualism: multilingual experience, interference control and regional grey matter volume"

#### 1 GAM(M)S FORMULAS

Generalised additive models (GAMs) (Hastie and Tibshirani, 1986) and generalised additive mixed models (GAMMs) (Wood, 2017) were implemented using the *gam()* function from the R package *mgcv* (Wood, 2017). For both the behavioural and brain analyses, linear and smooth models were compared based on the Akaike Information Criterion (AIC; Leeuw, 1989). Models were initially estimated using Maximum Likelihood (ML; Fisher, 1922) for model comparison, and the model with the lowest AIC was subsequently refitted using Restricted Maximum Likelihood (REML; Corbeil and Searle, 1976). The exact model specifications implemented in R are provided below.

##### 1.1 Behavioural analyses GAMs formulas

The behavioural analyses investigated the relationship between interference control and multilingual experience. We compared two GAMs: a linear model and a smooth model that allows the relationship between multilingual experience and interference control to deviate from linearity. Age and sex were included as linear control variables. The exact model specifications implemented in R are provided below.

###### 1.1.1 Smooth behavioural GAM formula

```
reversed interference control score ~ s(multilingual experience score) + age
    + sex
```

###### 1.1.2 Linear behavioural GAM formula

```
reversed interference control score ~ multilingual experience score + age +
   sex
```

##### 1.2 Brain analyses GAMMs formulas

The brain analyses investigated the relationships between multilingual experience, interference control, their interaction and the volumes of brain areas underlying inhibition (ROIs). Two GAMMs were compared: a linear model and a smooth model allowing non-linear relationships to be modelled across ROIs. Age, sex, and total brain volume were included as linear control variables, and participant ID was included as a random effect to account for the non-independence of multiple ROI volume measurements obtained from the same participant. The exact model specifications implemented in R are provided below.

###### 1.2.1 Smooth brain GAMM formula

```
brain area volume ~
    multilingual experience score +
    reversed interference control score +
    brain area names +
    multilingual experience score:reversed interference control score +
    s(multilingual experience score, by = brain area names) +
    s(reversed interference control score, by = brain area names) +
    ti(multilingual experience score, reversed interference control score,
```

```
       by = brain area names) +
    age +
    sex +
    total volume +
    s(participant ID, bs = "re")
```

##### 1.2.2 Linear brain GAMM formula

```
brain area volume ~ multilingual experience score +
                    reversed interference control score +
                    brain area names +
                    multilingual experience score:reversed interference
   control score +
                    multilingual experience score:brain area names +
                    reversed interference control score:brain area names +
                    multilingual experience score:reversed interference
   control score:
                    brain area names +
                    age +
                    sex +
                    total volume +
                    s(participant ID, bs = "re")
```

### 2 BEHAVIOURAL ANALYSES

#### 2.1 Result tables behavioural analyses

This section presents the complete results of both the behavioural linear GAM model (Table S1) and the behavioural smooth GAM model (Table S2). The behavioural models investigated the relationship between interference control and multilingual experience. Model comparison based on AIC indicated that allowing the relationship between multilingual experience and interference control to deviate from linearity did not improve model fit (AIC = 312.0103) relative to a model assuming an exclusively linear relationship (AIC = 312.0102, $\Delta$AIC = 0.0001). Accordingly, the linear GAM model was retained as the final model.

| Predictor | Estimate | $SE$ | $t$ | $p$ | FDR $p$ |
| --- | ---: | ---: | ---: | ---: | ---: |
| **Parametric coefficients** | | | | | |
| Intercept | 0.864 | 0.457 | 1.89 | .062 | |
| Age | -0.031 | 0.019 | -1.63 | .107 | |
| Sex | -0.371 | 0.197 | -1.88 | .063 | |
| **Main effect** | | | | | |
| Multilingual experience | -0.202 | 0.100 | -2.03 | **.045** | **.045** |

Adjusted $R^2$ = 0.106; deviance explained = 13.1%; $n$ = 112.

**Table S1.** The table show the results of the behavioural linear GAMM model investigating the relationship between multilingual experience and inhibitory control. Parameter estimates, standard errors ($SE$), $t$-values, $p$-values, and false discovery rate (FDR) $p$-values are reported, along with the adjusted $R^2$, percentage of deviance explained, and sample size ($n$). Significant FDR $p$-values ($p < .05$) are shown in bold.

| **Parametric coefficients** | | | | |
|---|---:|---:|---:|---:|
| Predictor | Estimate | $SE$ | $t$ | $p$ |
| Intercept | 0.864 | 0.457 | 1.88 | .062 |
| Age | -0.031 | 0.019 | -1.63 | .107 |
| Sex | -0.371 | 0.197 | -1.88 | .063 |
| **Smooth terms** | | | | |
| Predictor | edf | $F$ | $p$ | FDR $p$ |
| Multilingual experience | 1 | 4.127 | **.045** | **.045** |

Adjusted $R^2$ = 0.106; deviance explained = 13.1%; $n$ = 112.

**Table S2.** The table shows the results of the behavioural smooth GAMM model investigating the relationship between multilingual experience and inhibitory control. The first section reports parameter estimates, standard errors ($SE$), $t$-values, uncorrected $p$-values, and FDR $p$-values ofthe parametric coefficients, while the second section reports estimated degrees of freedom ($edf$), $F$-values, and $p$-values are of the smooth term, along with the adjusted $R^2$, percentage of deviance explained, and sample size ($n$). Significant FDR $p$-values ($p < .05$) are shown in bold.

#### 2.2 Figures behavioural analyses

This section presents the negative linear fit estimated by the smooth behavioural GAMM (Figure S1), as well as a comparison of the linear and smooth fits estimated by the two behavioural models for the relationship between multilingual experience and inhibitory control (Figure S2).

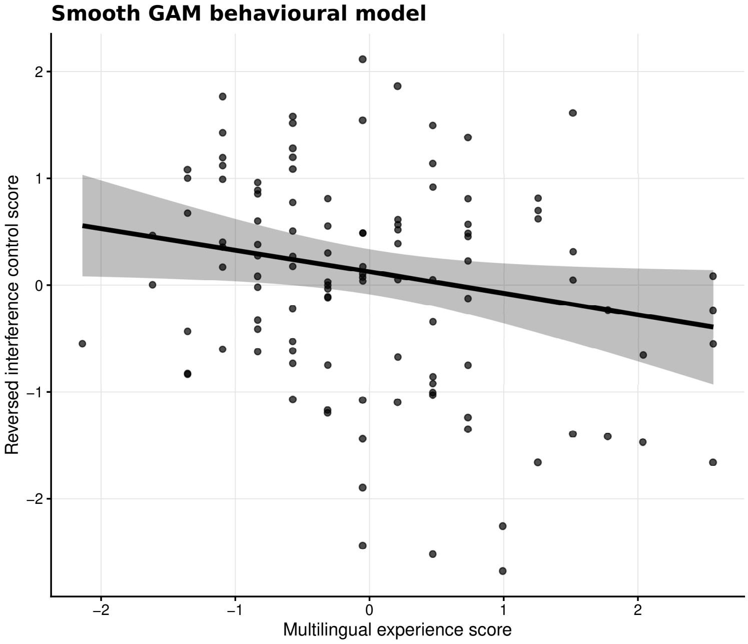



**Figure S1:** Relationship between multilingual experience and inhibitory control. The figure illustrates the linear negative relationship between the multilingual experience score (x-axis) and the reverse-coded interference score (Y-axis: higher scores indicate better interference control performance). The solid line represents the fitted smooth GAMM, and the shaded area denotes the 95% confidence interval. All reported $p$-values are corrected for multiple comparisons across data modalities using Benjamini–Hochberg procedure (i.e., FDR) (Benjamini and Hochberg, 1995).

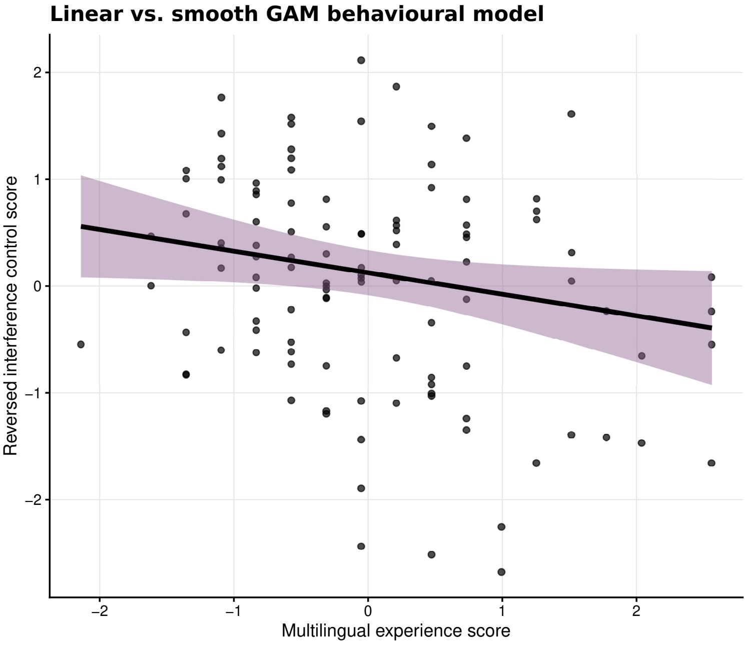


**Figure S2:** Relationship between multilingual experience and inhibitory control. The figure illustrates the comparison between the linear and smooth GAMM fits of the relationship between the multilingual experience score (X-axis) and the reverse-coded interference score (Y-axis: higher scores indicate better interference control performance). The black line represents the fitted linear GAMM retained based on the AIC, whereas the pink line represents the alternative smooth GAMM fit. The grey and pink shaded areas denote the 95% confidence intervals of the fitted linear and smooth GAMMs, respectively. Because the two fitted models completely overlap, the smooth fit and its confidence interval are largely obscured by the linear fit. All reported $p$-values are corrected for multiple comparisons across data modalities using Benjamini–Hochberg procedure (i.e., FDR) (Benjamini and Hochberg, 1995).

### 3 BRAIN ANALYSES

This section presents the complete results of both the brain linear GAMM (Table S3) and the brain smooth GAMM models (Table S4). The brain models investigated the relationships between multilingual experience, inhibitory control, their interaction and the volumes of inhibition-related ROIs. Model comparison based on AIC indicated that allowing nonlinear relationships between ROI volumes and multilingual experience and inhibitory control resulted in a better fit (AIC = 4867.650) than a model assuming exclusively linear relationships (AIC = 4874.794, $\Delta$AIC = 7.144). Accordingly, the smooth GAMM was retained as the final model.

#### 3.1 Result tables brain analyses

| Predictor | Estimate | $SE$ | $t$ | $p$ | FDR $p$ |
|---|---:|---:|---:|---:|---:|
| **Parametric coefficients** | | | | | |
| Intercept | -0.013 | 0.089 | -0.14 | .889 | |
| Age | -0.119 | 0.044 | -2.73 | **.006** | |
| Sex | -0.073 | 0.098 | -0.75 | .454 | |
| Total brain volume | 0.520 | 0.046 | 11.36 | $<$**.001** | |
| **Main effects** | | | | | |
| Multilingual experience | -0.068 | 0.087 | -0.78 | .436 | |

| | | | | | |
|---|---|---|---|---|---|
| Interference control | 0.136 | 0.087 | 1.57 | .117 | |
| **2-way interactions** | | | | | |
| Multilingual experience × Interference control | -0.123 | 0.093 | -1.33 | .184 | |
| Multilingual experience × left antINS | 0.035 | 0.110 | 0.31 | .753 | .753 |
| Multilingual experience × left caudate | -0.057 | 0.110 | -0.52 | .603 | .603 |
| Multilingual experience × left DLPFC | -0.025 | 0.110 | -0.23 | .821 | .980 |
| Multilingual experience × left IFG BA44 | -0.033 | 0.110 | -0.30 | .763 | .945 |
| Multilingual experience × left IFG BA45 | -0.017 | 0.110 | -0.16 | .875 | .929 |
| Multilingual experience × left IFG BA47 | -0.019 | 0.110 | -0.17 | .862 | .929 |
| Multilingual experience × left putamen | -0.033 | 0.110 | -0.30 | .761 | .898 |
| Multilingual experience × left pre-SMA | -0.135 | 0.110 | -1.23 | .218 | .320 |
| Multilingual experience × right ACC | 0.147 | 0.110 | 1.34 | .180 | .241 |
| Multilingual experience × right antINS | -0.015 | 0.110 | -0.14 | .891 | .943 |
| Multilingual experience × right caudate | -0.033 | 0.110 | -0.30 | .762 | .768 |
| Multilingual experience × right DLPFC | 0.032 | 0.110 | 0.29 | .774 | .774 |
| Multilingual experience × right IFG BA44 | -0.038 | 0.110 | -0.34 | .732 | .999 |
| Multilingual experience × right IFG BA45 | 0.011 | 0.110 | 0.10 | .921 | .921 |
| Multilingual experience × right IFG BA47 | -0.038 | 0.110 | -0.34 | .732 | .955 |
| Multilingual experience × right putamen | -0.022 | 0.110 | -0.20 | .839 | .974 |
| Multilingual experience × right pre-SMA | -0.041 | 0.110 | -0.38 | .706 | .806 |
| Interference control × left antINS | -0.294 | 0.111 | -2.66 | **.008** | **.016** |
| Interference control × left caudate | -0.113 | 0.111 | -1.02 | .309 | .342 |
| Interference control × left DLPFC | -0.049 | 0.111 | -0.44 | .658 | .658 |
| Interference control × left IFG BA44 | -0.042 | 0.111 | -0.38 | .706 | .706 |
| Interference control × left IFG BA45 | -0.138 | 0.111 | -1.24 | .214 | .427 |
| Interference control × left IFG BA47 | -0.058 | 0.111 | -0.53 | .598 | .597 |
| Interference control × left putamen | -0.300 | 0.111 | -2.71 | **.007** | **.013** |
| Interference control × left pre-SMA | -0.169 | 0.111 | -1.52 | .128 | .255 |
| Interference control × right ACC | -0.194 | 0.111 | -1.75 | .080 | .161 |
| Interference control × right antINS | -0.410 | 0.111 | -3.70 | $<$**.001** | $<$**.001** |
| Interference control × right caudate | -0.150 | 0.111 | -1.36 | .175 | .229 |
| Interference control × right DLPFC | -0.185 | 0.111 | -1.67 | .095 | .190 |
| Interference control × right IFG BA44 | -0.086 | 0.111 | -0.78 | .435 | .658 |
| Interference control × right IFG BA45 | -0.123 | 0.111 | -1.11 | .267 | .535 |
| Interference control × right IFG BA47 | -0.144 | 0.111 | -1.30 | .195 | .390 |
| Interference control × right putamen | -0.277 | 0.111 | -2.50 | **.012** | **.025** |
| Interference control × right pre-SMA | -0.067 | 0.111 | -0.61 | .545 | .757 |
| **3-way interactions** | | | | | |
| Multilingual × Interference control × left antINS | 0.070 | 0.118 | 0.59 | .554 | .880 |
| Multilingual × Interference control × left caudate | 0.187 | 0.118 | 1.58 | .114 | .228 |
| Multilingual × Interference control × left DLPFC | 0.200 | 0.118 | 1.68 | .092 | .185 |
| Multilingual × Interference control × left IFG BA44 | 0.040 | 0.118 | 0.34 | .734 | .734 |
| Multilingual × Interference control × left IFG BA45 | 0.159 | 0.118 | 1.34 | .180 | .361 |
| Multilingual × Interference control × left IFG BA47 | 0.074 | 0.118 | 0.62 | .534 | .808 |
| Multilingual × Interference control × left putamen | 0.047 | 0.118 | 0.40 | .689 | .971 |

| | | | | | |
|---|---|---|---|---|---|
| Multilingual × Interference control × left pre-SMA | 0.130 | 0.118 | 1.10 | .272 | .544 |
| Multilingual × Interference control × right ACC | -0.055 | 0.118 | -0.46 | .643 | .643 |
| Multilingual × Interference control × right antINS | 0.089 | 0.118 | 0.75 | .456 | .911 |
| Multilingual × Interference control × right caudate | 0.200 | 0.118 | 1.69 | .092 | .184 |
| Multilingual × Interference control × right DLPFC | 0.222 | 0.118 | 1.88 | .061 | .121 |
| Multilingual × Interference control × right IFG BA44 | -0.054 | 0.118 | -0.45 | .651 | .651 |
| Multilingual × Interference control × right IFG BA45 | 0.029 | 0.118 | 0.25 | .805 | .805 |
| Multilingual × Interference control × right IFG BA47 | 0.124 | 0.118 | 1.05 | .296 | .592 |
| Multilingual × Interference control × right putamen | 0.043 | 0.118 | 0.36 | .718 | .983 |
| Multilingual × Interference control × right pre-SMA | 0.196 | 0.118 | 1.66 | .098 | .195 |

Adjusted $R^2$ = 0.386; deviance explained = 43.4%; $n$ = 2016 (18 ROIs participants).

**Table S3:** The table shows the results of the linear GAMM brain model investigating the relationships between multilingual experience, inhibitory control, their interaction, and the volume of inhibition-related brain regions. Parameter estimates, standard errors, $t$-values, uncorrected $p$-values, and FDR $p$-values are reported for the main effects and two- and three-way interactions, along with the adjusted $R^2$, percentage of deviance explained, and number of observations ($n$). Significant FDR $p$-values ($p < .05$) are shown in bold.

| Predictor | Estimate | $SE$ | $t$ | $p$ |
|---|---|---|---|---|
| **Parametric coefficients** | | | | |
| Intercept | -0.012 | 0.090 | -0.13 | .899 |
| Age | -0.109 | 0.043 | -2.52 | **.0117** |
| Sex | -0.092 | 0.097 | -0.94 | .343 |
| Total brain volume | 0.530 | 0.045 | 11.69 | $<$**.001** |
| **Main effects** | | | | |
| Multilingual experience | -0.098 | 0.087 | -1.13 | .258 |
| Interference control | 0.025 | 0.090 | 0.27 | .783 |
| Multilingual experience × Interference control | -0.011 | 0.147 | -0.07 | .942 |

| Predictor | $edf$ | $F$ | $p$ | FDR $p$ |
|---|---|---|---|---|
| **Smooth terms 2-way interactions** | | | | |
| Multilingual experience × left ACC | 1.000 | 0.074 | .785 | .785 |
| Multilingual experience × left antINS | 1.000 | 0.284 | .594 | .753 |
| Multilingual experience × left caudate | 1.610 | 0.538 | .583 | .603 |
| Multilingual experience × left DLPFC | 1.000 | 0.001 | .980 | .980 |
| Multilingual experience × left IFG BA44 | 1.000 | 0.005 | .945 | .945 |
| Multilingual experience × left IFG BA45 | 1.000 | 0.008 | .929 | .929 |
| Multilingual experience × left IFG BA47 | 1.000 | 0.008 | .929 | .929 |
| Multilingual experience × left putamen | 1.000 | 0.016 | .898 | .898 |
| Multilingual experience × left pre-SMA | 1.000 | 0.989 | .320 | .320 |
| Multilingual experience × right ACC | 1.000 | 1.376 | .241 | .241 |
| Multilingual experience × right antINS | 1.000 | 0.005 | .943 | .943 |
| Multilingual experience × right caudate | 1.421 | 0.279 | .768 | .768 |
| Multilingual experience × right DLPFC | 1.183 | 0.354 | .733 | .774 |
| Multilingual experience × right IFG BA44 | 9.461 | 0.013 | .999 | .999 |
| Multilingual experience × right IFG BA45 | 1.852 | 1.030 | .399 | .798 |

| | | | | |
|---|---|---|---|---|
| Multilingual experience × right IFG BA47 | 1.000 | 0.003 | .955 | .955 |
| Multilingual experience × right putamen | 1.000 | 0.001 | .974 | .974 |
| Multilingual experience × right pre-SMA | 1.000 | 0.061 | .806 | .806 |
| Interference control × left ACC | 1.827 | 0.865 | .383 | .383 |
| Interference control × left antINS | 1.580 | 1.852 | .184 | .184 |
| Interference control × left caudate | 2.231 | 0.912 | .342 | .342 |
| Interference control × left DLPFC | 1.000 | 0.324 | .569 | .658 |
| Interference control × left IFG BA44 | 1.000 | 0.401 | .527 | .706 |
| Interference control × left IFG BA45 | 1.000 | 0.046 | .830 | .830 |
| Interference control × left IFG BA47 | 1.000 | 0.298 | .585 | .597 |
| Interference control × left putamen | 2.381 | 2.459 | .061 | .061 |
| Interference control × left pre-SMA | 1.001 | 0.237 | .626 | .626 |
| Interference control × right ACC | 1.000 | 1.699 | .193 | .192 |
| Interference control × right antINS | 1.714 | 3.734 | **.024** | **.024** |
| Interference control × right caudate | 2.247 | 1.348 | .229 | .229 |
| Interference control × right DLPFC | 1.000 | 0.473 | .492 | .492 |
| Interference control × right IFG BA44 | 1.000 | 0.196 | .658 | .658 |
| Interference control × right IFG BA45 | 1.000 | 0.139 | .709 | .709 |
| Interference control × right IFG BA47 | 5.137 | 0.011 | .999 | .999 |
| Interference control × right putamen | 2.656 | 2.693 | **.039** | **.039** |
| Interference control × right pre-SMA | 1.000 | 0.096 | .757 | .757 |
| **Smooth terms 3-way interactions** | | | | |
| Multilingual experience × Interference control × left ACC | 5.000 | 1.218 | .337 | .337 |
| Multilingual experience × Interference control × left antINS | 1.000 | 0.023 | .880 | .880 |
| Multilingual experience × Interference control × left caudate | 1.000 | 0.400 | .527 | .527 |
| Multilingual experience × Interference control × left DLPFC | 1.000 | 0.280 | .597 | .597 |
| Multilingual experience × Interference control × left IFG BA44 | 1.001 | 0.198 | .656 | .656 |
| Multilingual experience × Interference control × left IFG BA45 | 1.000 | 0.078 | .781 | .781 |
| Multilingual experience × Interference control × left IFG BA47 | 2.702 | 0.377 | .808 | .808 |
| Multilingual experience × Interference control × left putamen | 1.000 | 0.001 | .971 | .971 |
| Multilingual experience × Interference control × left pre-SMA | 1.000 | 0.011 | .918 | .918 |
| Multilingual experience × Interference control × right ACC | 4.510 | 1.592 | .167 | .167 |
| Multilingual experience × Interference control × right antINS | 1.000 | 0.000 | .987 | .987 |
| Multilingual experience × Interference control × right caudate | 1.000 | 0.623 | .430 | .430 |
| Multilingual experience × Interference control × right DLPFC | 1.169 | 0.270 | .598 | .598 |
| Multilingual experience × Interference control × right IFG BA44 | 1.597 | 0.914 | .359 | .359 |
| Multilingual experience × Interference control × right IFG BA45 | 3.519 | 1.499 | .193 | .193 |
| Multilingual experience × Interference control × right IFG BA47 | 1.940 | 0.636 | .706 | .706 |
| Multilingual experience × Interference control × right putamen | 1.000 | 0.001 | .983 | .983 |
| Multilingual experience × Interference control × right pre-SMA | 1.462 | 0.534 | .658 | .658 |

Adjusted $R^2$ = 0.405; deviance explained = 45.9%; $n$ = 2016 (18 ROIs participants)

**Table S4:** The table shows the results of the smooth GAMM brain model investigating the relationships between multilingual experience, inhibitory control, their interaction and the volume of inhibition-related brain regions. The first section reports parameter estimates, standard errors ($SE$), $t$-values, and $p$-values for the parametric coefficients. The second section reports estimated degrees of freedom ($edf$), $F$-values, uncorrected $p$-values, and FDR $p$-values for the smooth terms. The adjusted $R^2$, percentage of deviance explained, and number of observations ($n$) are also reported. Significant FDR $p$-values ($p < .05$) are shown in bold.

#### 3.2 Results and discussion linear GAMM brain model

The linear brain structural analysis revealed no significant relationships between multilingual experience and ROI volumes; additionally, most ROI volumes were not associated with the interference control score, except for four negative linear relationships between the interference control score and the volume of the bilateral anterior insula and bilateral putamen (Figure S3, panel (A) left anterior insula, (B) right anterior insula, (C) left putamen, (D) right putamen). Additionally, no interactions between multilingual experience, interference control, and the ROI volumes were found.

The bilateral anterior insula is a key component of the salience network, with the right anterior insula playing an important role in attentional control and the left anterior insula being more closely involved in language and cognitive control (Molnar-Szakacs and Uddin, 2022; Uddin et al., 2017). Similarly, the basal ganglia are involved in executive control, with the right putamen contributing to action and thought suppression, and the left putamen being implicated in automatization and language switching (Guo et al., 2018; Nakajima et al., 2022; Viñas-Guasch and Wu, 2017). The observed negative relationships between bilateral anterior insula and bilateral putamen volumes and inhibitory performance may therefore be consistent with a greater processing efficiency associated with smaller volumes. However, given the cross-sectional design of the present study, this interpretation remains speculative.

#### 3.3 Figures brain analyses

This section presents the negative linear fits estimated by the linear brain GAMM between inhibitory performance and the volumes of (A) the left anterior insula, (B) the left putamen, (C) the right anterior insula, and (D) the right putamen (Figure S3). It also presents a comparison of the linear and smooth GAMM fits estimated by the two brain models for the relationships between inhibitory performance and (A) right anterior insula volume and (B) right putamen volume (Figure S4).

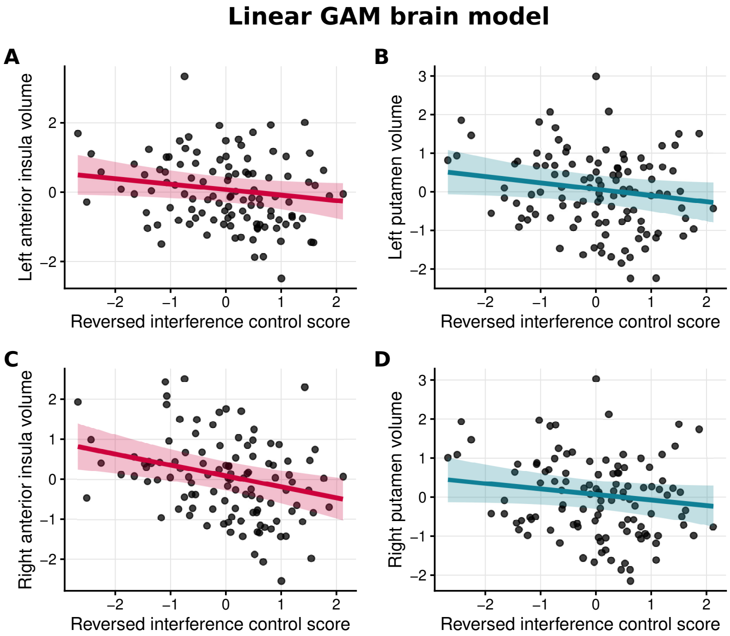


**Figure S3:** Relationship between ROI volume and inhibitory control performance. The figure illustrates the relationship between the reverse-coded interference control score (X-axis: higher scores indicate better interference control performance) and the ROI volume (Y-axis). The solid line represents the fitted linear GAMM, and the shaded area denotes the 95% confidence interval. **(A)** Left anterior insula volume exhibited a negative linear relationship with interference control performance. **(B)** Left putamen volume exhibited a negative linear relationship with interference control performance. **(C)** Right anterior insula volume exhibited a negative linear relationship with interference control performance. **(D)** Right putamen volume exhibited a negative linear relationship with interference control performance. All reported $p$-values corrected for multiple comparisons across data modalities using Benjamini–Hochberg procedure (i.e., FDR) (Benjamini and Hochberg, 1995).

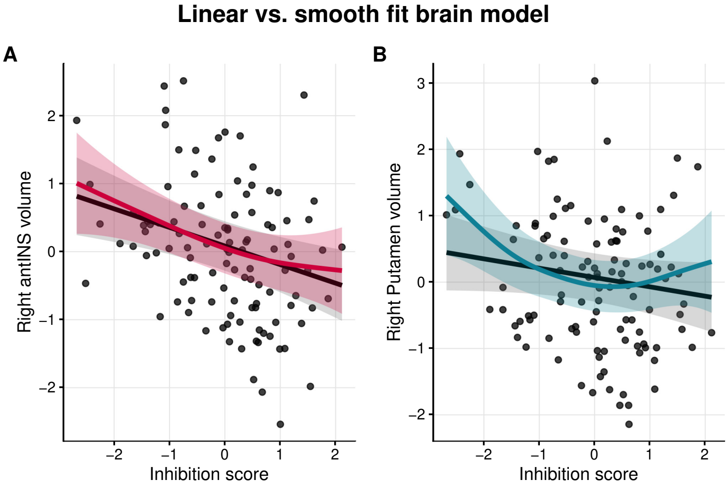


**Figure S4:** Comparison of the linear and smooth GAMM fits relating interference control performance to ROI volume. The figure compares the fitted smooth GAMM, which was retained based on the AIC, with the alternative linear GAMM that was not retained. The figure illustrate the relationship between the reverse-coded interference control score (X-axis :higher scores indicate better interference control performance) and ROI volume (Y-axis). The black line represents the alternative fitted linear GAMM, whereas the coloured line represents the retained smooth GAMM. The grey and coloured shaded areas denote the 95% confidence intervals of the fitted linear and smooth GAMMs, respectively. **(A)** Right anterior insula volume and interference control score relationships.**(B)** Right putamen volume and interference control score relationships. All reported $p$-values are corrected for multiple comparisons across data modalities using Benjamini–Hochberg procedure (i.e., FDR) (Benjamini and Hochberg, 1995).

### 4 EXPLORATORY VERTEX-WISE MORPHOMETRY

To complement the main ROI-based analyses and test for more spatially localised cortical, we conducted exploratory surface-based vertex-wise analyses using FreeSurfer (version 7; Fischl, 2012). Specifically, we examined whether bilateral ACC, antINS, DLPFC, IFG (BA44, BA45, BA47) and pre-SMA grey-matter volume at each surface vertex was associated with interference control, multilingual experience, or their interaction. The analyses were restricted using a binary mask comprising the cortical ROIs included in the main analyses. The subcortical ROIs – the bilateral caudate nuclei and putamina – were therefore not included in the vertex-wise analyses. A 10-mm smoothing kernel was applied, and age, sex, and total brain volume were included as covariates. Analyses were conducted separately for each hemisphere. Multiple comparison correction was performed using FreeSurfer’s Monte Carlo simulation, with a cluster-forming threshold of 1.3 (corresponding to $p < 0.05$) and a cluster-wise significance threshold of 0.05 for a two-sided test. No cortical clusters or vertices survived this correction.
